# *tidytracks*: An expressive and efficient grammar for reproducible animal-tracking analyses

**DOI:** 10.64898/2026.12.18.774525

**Authors:** Elizabeth J. Pearmain, Paul C. Whitelaw, Holly R. W. Pickett, Andrea Manica

## Abstract

1. Modern biologging technologies generate large, high-resolution animal-movement datasets, but routine preprocessing and exploratory analysis commonly require switching between several R packages with different data structures, obscuring analytical decisions and increasing opportunities for error.
2. We present **tidytracks**, an R package that provides an expressive, tidyverse-friendly grammar for processing, analysing, and visualising animal-tracking data. Built on **move2** objects and the **sf** spatial framework, **tidytracks** stores spatiotemporal events together with linked track-level metadata, and organises operations according to whether they act on events, tracks, or complete tracking datasets.
3. We describe the package philosophy and demonstrate its application including data cleaning and preprocessing, summarising, mapping, and animating tracks, and estimating home-ranges. **tidytracks** verbs compose naturally with **dplyr** and **ggplot2**, allowing complete workflows to be expressed as readable pipelines. Functions are optimised for performance, allowing fast exploration of large datasets.
4. By joining a stable data representation to a coherent grammar of functions, **tidytracks** makes the structure and sequence of movement analyses explicit, improving legibility and reproducibility.

## 1 Introduction

Advances in biologging technology such as miniaturised GPS loggers, improved battery capacity, and remote data retrieval are allowing researchers to collect longer and finer-scale tracking datasets across a wide range of animal taxa. These data provide unprecedented opportunities to study animal behaviour, space-use, migration, habitat selection, and interactions with changing environments (Nathan et al., 2022). They also create a practical problem: before biological hypotheses can be evaluated, large tables of locations must be validated, processed, and explored in a way that is transparent and reproducible.

Movement datasets combine event-level measurements (timestamp, location, sensor values) with metadata that apply to an entire track, deployment, or individual. Common steps including speed filtering, trip segmentation, and home-range estimation are often implemented by combining several specialised R packages (R Core Team, 2026), each with its own data structures and conventions (Joo et al., 2020). Repeated conversion among classes can make workflows verbose and harder for collaborators and reviewers to follow, and can introduce errors when identifiers, coordinate reference systems, units, or metadata are lost. This difficulty is not merely inconvenience. Reproducible science depends on making the sequence of analytical decisions visible and executable. A useful software framework should therefore supply more than a collection of functions: it should provide a grammar in which common operations have predictable names, inputs, and outputs, and can be composed into a transparent pipeline (Wickham et al., 2019).

Recent developments in the R ecosystem provide the foundations for such a framework. The **sf** package (Pebesma, 2018) supplies a standard representation for spatial vector data, the **move2** data class (Kranstauber et al., 2024) represents movement events with linked track-level information, and the **tidyverse** (Wickham et al., 2019) has established a widely used grammar for tabular data manipulation and visualisation, in which code reads in the order in which operations are applied. For ecological analyses, this style can make the correspondence between code and scientific procedure clear. However, many movement-analysis tasks still require users to leave this grammar or work around bespoke classes.

Here we introduce **tidytracks**, an R package of tidyverse-friendly tools for processing, analysing, and visualising animal tracking data. Built on **move2** and **sf** rather than defining another data class, its grammar condenses complex workflows into a sequence of interpretable operations and provides a consistent framework for data preparation, quality control, exploratory analysis, and hand-off to downstream models. The package is developed on GitHub, with vignettes on the package website (Table 1).

**Table 1.** Published vignettes on the tidytracks package.

| **Title** | **URL** |
|---|---|
| Get started (overview) | https://evolecolgroup.github.io/tidytracks/articles/tidytracks |
| Reading and cleaning data | https://evolecolgroup.github.io/tidytracks/articles/reading_cleaning |
| Animations and maps | https://evolecolgroup.github.io/tidytracks/articles/animations |
| Movement models with ctmm | https://evolecolgroup.github.io/tidytracks/articles/ctmm_models |
| Benchmark of common track operations | https://evolecolgroup.github.io/tidytracks/articles/benchmark |
| Benchmark of home-range estimators | https://evolecolgroup.github.io/tidytracks/articles/hr_benchmark |

## 2 The tidytracks package

### 2.1 Design principles

**tidytracks** was developed around four linked goals. First, it should preserve a clear and non-redundant representation of tracking events and metadata, using **move2** objects (2.2). Second, it should provide an expressive grammar in which function names reveal both the level of operation (event, track, or dataset) and the type of output returned (2.3). Third, it should compose with familiar **tidyverse** verbs and spatial tools, returning tidy or **sf**-compatible objects so that users can extend rather than abandon their existing workflows (2.4). Fourth, frequently repeated preprocessing operations should be fast enough for interactive work with realistic datasets without hiding assumptions, units, or intermediate results (2.5). These goals are mutually reinforcing: predictable return values make pipelines easier to follow, a stable data structure reduces computational overheads of data conversions, and fast functions make it practical to retain intermediate checks and visualisations rather than omitting them to save computation time.

### 2.2 Data structures and relational representation

A **tidytracks** dataset is a **move2** object (Kranstauber et al., 2024): a table of time-stamped events (e.g. location fixes) with **sf** point geometries, linked by a track identifier to a track-level metadata table. Variables that vary among events, such as fix quality or sensor measurements, remain in the events table. Variables that are constant within a track, such as the animal identifier, sex, deployment date, or colony location, are stored once in the linked metadata table. This relational arrangement avoids repeating metadata across thousands of rows and makes clear the scale at which each variable is meaningful.

**tt_read_data()** imports data from CSV files, usually obtained directly from loggers or databases such as the BirdLife Seabird Tracking Database (Carneiro et al., 2024); the **movebank_** functions from **move2** import directly from Movebank (Kays et al., 2022). For CSVs, the user specifies the track identifier, location coordinate, and date-time columns. Columns whose values are constant within tracks can be moved to the metadata table automatically on import, or moved between tables later with **as_meta_column()** and **as_event_column()**. Printing the object reports the designated identifiers, temporal extent, geometry type, bounding box, and coordinate reference system (CRS), which travels with the data and is changed with **sf::st_transform(). show_meta()** displays the linked metadata, and **filter_by_meta()** filters whole tables of tracks using metadata fields without duplicating them into the events table. **tt_write_data()** exports the object to CSV, with events and metadata combined or in two separate files, for data archiving or exchange.

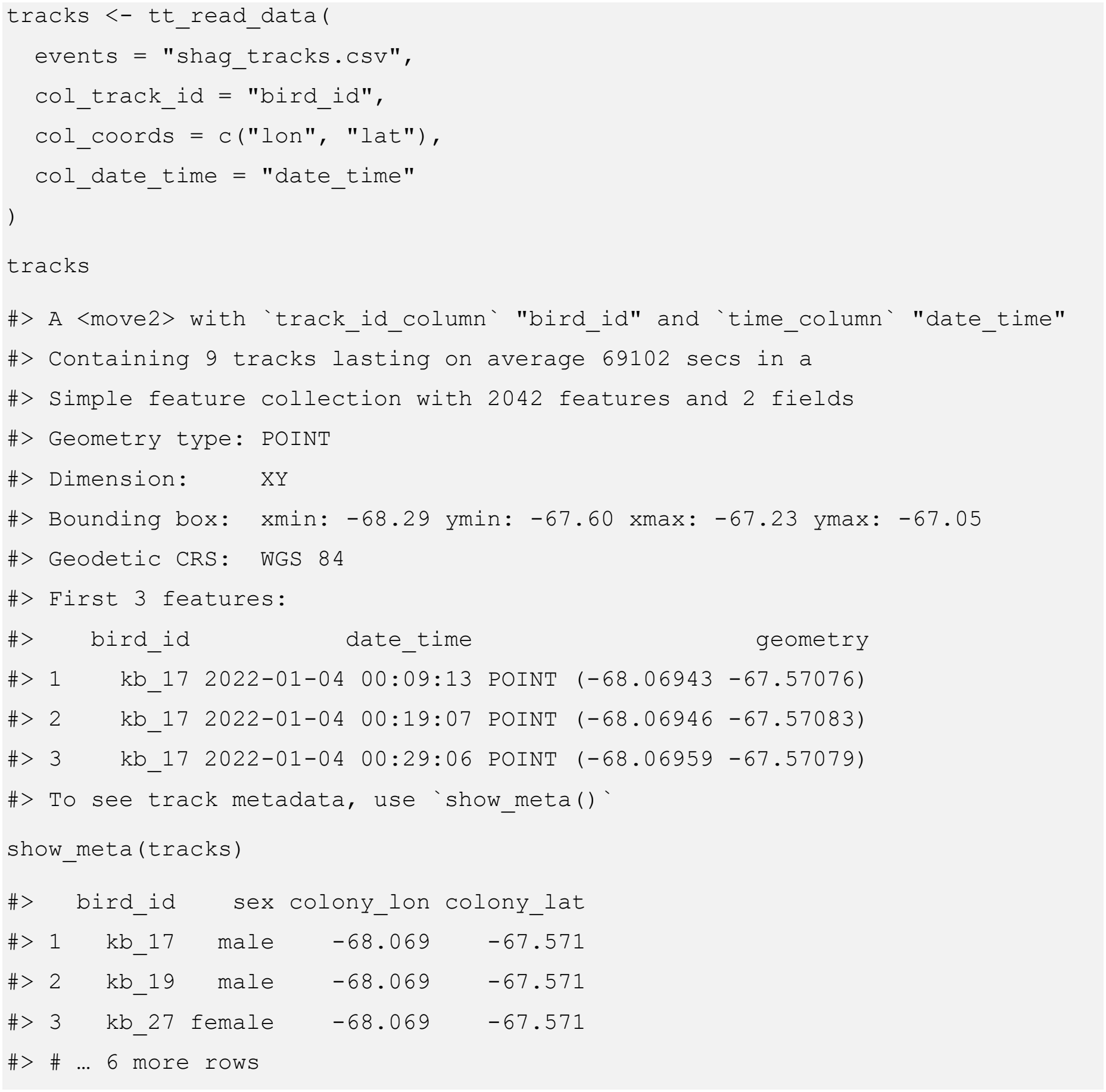

### 2.3 An expressive grammar for movement data

The function naming scheme is central to **tidytracks**; the prefix indicates the level of operation while the suffix indicates the ecological quantity or action (Figure 1). Event functions such as **event_speed()** and **event_azimuth()** return per-event values and can therefore be used within **dplyr**’s **mutate()** function to add columns directly to the events table. **event_time()** and **event_track_id()** provide stable accessors for the designated time and track columns. Track-level functions such as **track_duration()** and **track_summary_stats()** return per-track values or summary tables with one row per track. Functions prefixed **tt_** transform the whole table of tracks, for example by speed-filtering (**tt_clean_mcconnell()**) or splitting tracks into central-place foraging trips (**tt_split_trips()**). Input units (e.g. for distances, durations, and speeds) must be specified with the **units** package (Pebesma et al., 2016), and any output column that has units is also returned as a **units** object to avoid any possible confusion.

**Figure 1.**
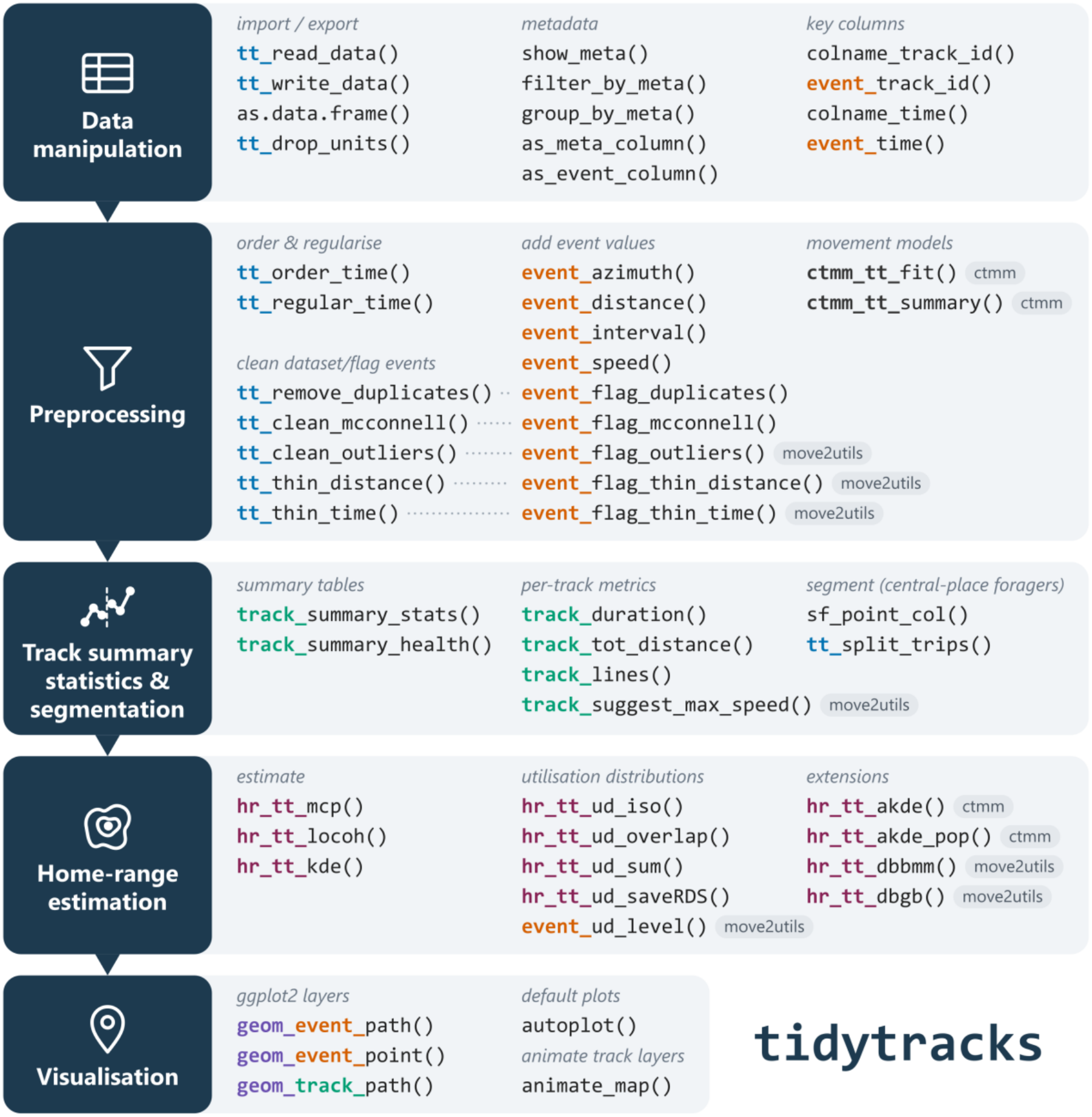
Schematic of tidytracks functions, with prefixes coloured by theme or scale of operation and linked packages indicated.

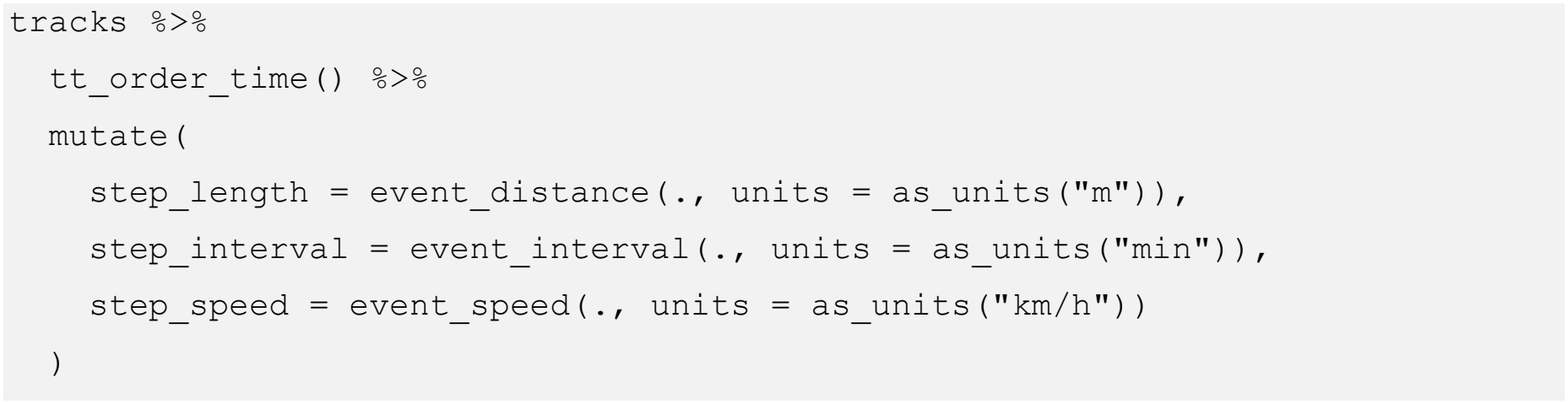

This code reads as a description of the processing: order observations within tracks, then for each event add distance, time interval, and speed to the next event. This correspondence between scientific procedure and software expression aids legibility and reproducibility. Intermediate objects can be printed, plotted, or tested, and each transformation can be moved, removed, or parameterised without re-writing the rest of the workflow. The grammar also reduces the amount of package-specific knowledge required to read and understand an analysis.

### 2.4 Functionality

#### 2.4.1 Data quality, ordering, and temporal regularisation

Reliable movement metrics require events to be time-ordered within tracks. **tt_order_time()** explicitly orders events, while **track_summary_health()** supports an initial assessment of track quality including sampling intervals and missing points.

Researchers can explore diagnostic variables generated by event functions before deciding how to treat suspect observations. This distinction between flagging and modifying data is important: **event_flag_mcconnell()** identifies unrealistic locations, whereas **tt_clean_mcconnell()** applies a specified action to the whole dataset.

The cleaning function accepts a biologically informed maximum speed supplied with specified units, and applies the McConnell speed filter (McConnell et al., 1992), as implemented in the **trip** package (Sumner, 2011). Flagged observations may be removed, replaced by null geometry while preserving their timestamps, or interpolated from retained observations – a choice made clear by the **flag_action** parameter. Optionally, the algorithm is extended to also evaluate the first two and last two locations of each track. Exposing these alternatives prevents a cleaning decision from being hidden inside a generic “remove outliers” step. There is deliberately no default maximum speed, which must be chosen for the study species. Alternative outlier identification using the **move2utils** package (Kranstauber et al., 2026) is similarly available via **event_flag_outliers()** and **tt_clean_outliers()**.

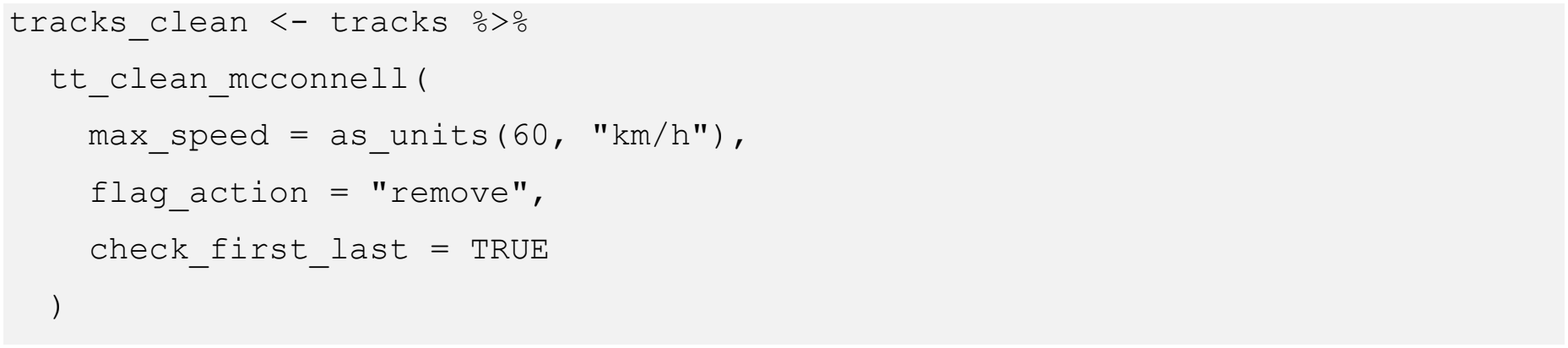

Some analyses require regular sampling intervals or matching timestamps among individuals. **tt_regular_time()** constructs a regular grid for each track and linearly interpolates positions along the observed path. The interval and optional maximum time gap are supplied with time units, and **snap_times** can align grids to common time boundaries. Geographic tracks are interpolated along spherical paths, while projected data are handled in a way that preserves the original CRS. A maximum allowable time gap can prevent artificial locations from being inserted across long periods without observations. Interpolated locations are estimated rather than observed positions and may not reflect the animal’s true path, particularly when sampling frequency is low compared to movement speed. Visualising tracks before and after regularisation can help identify any spurious patterns or biases introduced.

#### 2.4.2 Trip segmentation and track summaries

For central-place foragers, the biologically meaningful unit of tracking is often a trip away from the nest, colony, or den, rather than an entire deployment. The central-place location for each track is stored in metadata, where it is created as an **sf** geometry using **sf_point_col(). tt_split_trips()** segments tracks into trips: discrete excursions beyond and back within a user-defined distance (**buffer_trip**) from the centre. The buffer distance should be appropriate to the spatial precision of the system and the biological definition of departure, and is specified with units. Trips are designated complete if they start and end within the buffer, and a larger **buffer_complete** can be used to make this check more tolerant. Users can retain only complete trips, or preserve incomplete trips and at-centre events for diagnostic purposes. The output changes the unit of tracking from track to trip: **trip_id** becomes the track identifier, while the original identifier and trip type are retained in metadata. Because the track identifier is the default grouping for subsequent **track_** and **hr_tt_** functions, summaries and home-ranges are then calculated per trip unless tracks are grouped at a higher level (see 2.4.3).

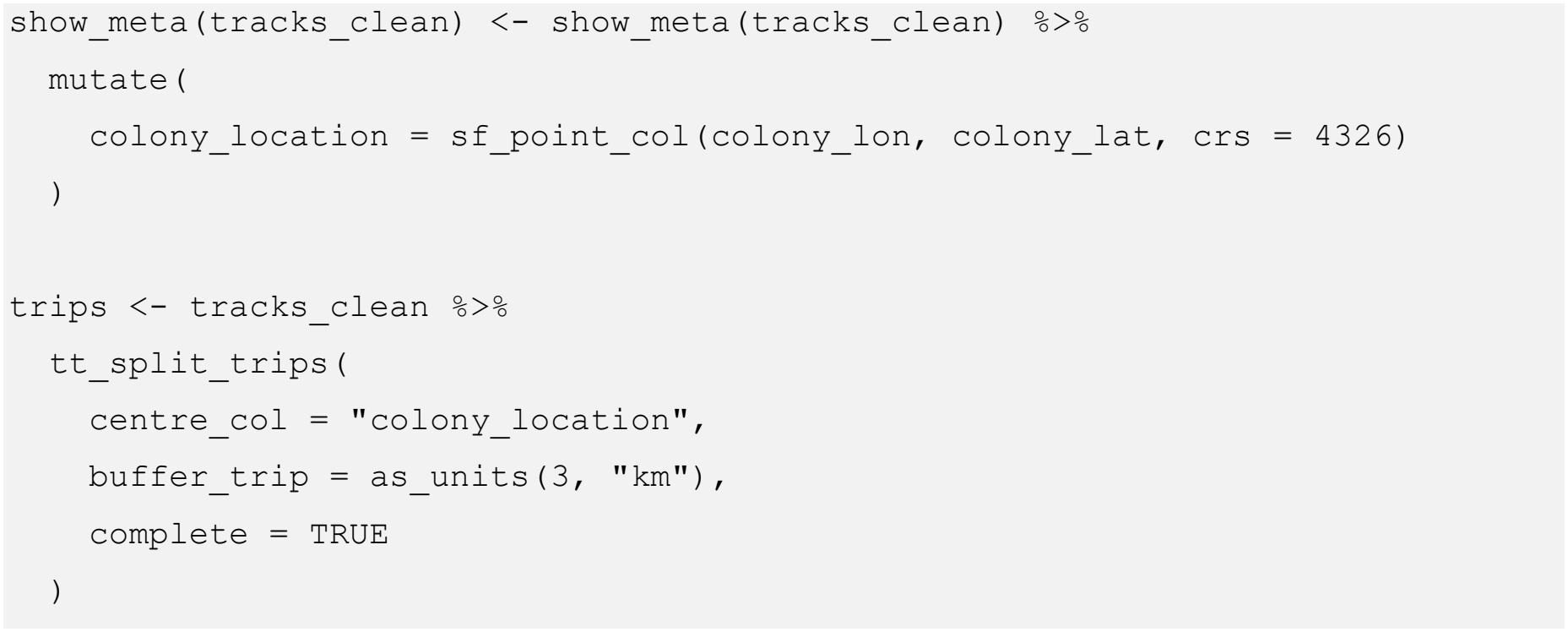

Per-track summary statistics are relevant both to non-central-place tracks and to central-place foraging trips. **track_summary_stats()** returns a table with one row per track (or per trip after segmentation) and includes duration, cumulative distance, coordinate extrema, and maximum distance from the supplied central place (or from the first location if no centre is given). Because the output is a table, summaries can be immediately joined to metadata, compared among groups, or passed to statistical models.

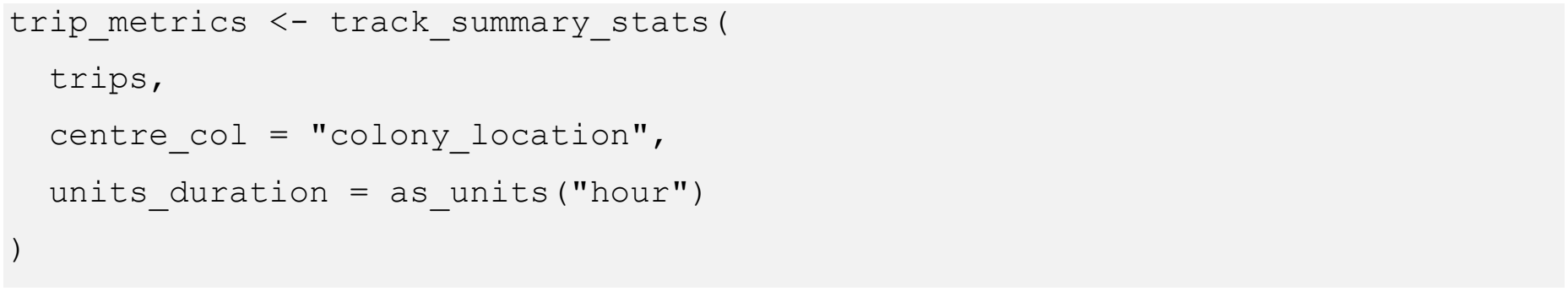

#### 2.4.3 Home-range estimation

Home-ranges can be represented as polygons or as continuous surfaces, called utilisation distributions (UDs), from which isopleth polygons can be extracted. **tidytracks** implements minimum convex polygons (MCP) and local convex hulls (LoCoH) with **hr_tt_mcp()** and **hr_tt_locoh()**, and estimates UDs by kernel density estimation (KDE) with **hr_tt_kde()**. Results are returned as a tidy table with one row per estimate. The columns hold the track or group identifier, the parameters, and either polygon geometries (**sf**) or UD rasters (**terra**, Hijmans et al., 2026). Each estimate therefore remains linked to the parameters used to create it, and the table can be joined to metadata, filtered, or plotted using standard **tidyverse** functions. For meaningful area calculation, tracks should be transformed to a suitable projected coordinate system before home-range estimation.

**hr_tt_kde()** accepts a specified numeric bandwidth or reference-bandwidth strategy (Gitzen et al., 2006), and the grid extent and resolution can be shared across all tracks or set per group. Users can keep full UDs, or return only the isopleths specified by **levels**, which saves memory when rasters are not needed. Isopleths can later be extracted from full UDs with **hr_tt_ud_iso()**. Full UDs can be compared with **hr_tt_ud_overlap()** using metrics including Bhattacharyya’s Affinity and Earth Mover’s Distance.

By default, all **hr_tt_** functions estimate one home-range per track (i.e. one per trip after **tt_split_trips()**). UDs from several tracks can be combined with **hr_tt_ud_sum()**, which normalises each UD so that tracks are weighted equally. Alternatively, using **group_by_meta()** pools all locations within a metadata group before estimation, for example to estimate one UD per individual from all its foraging trips.

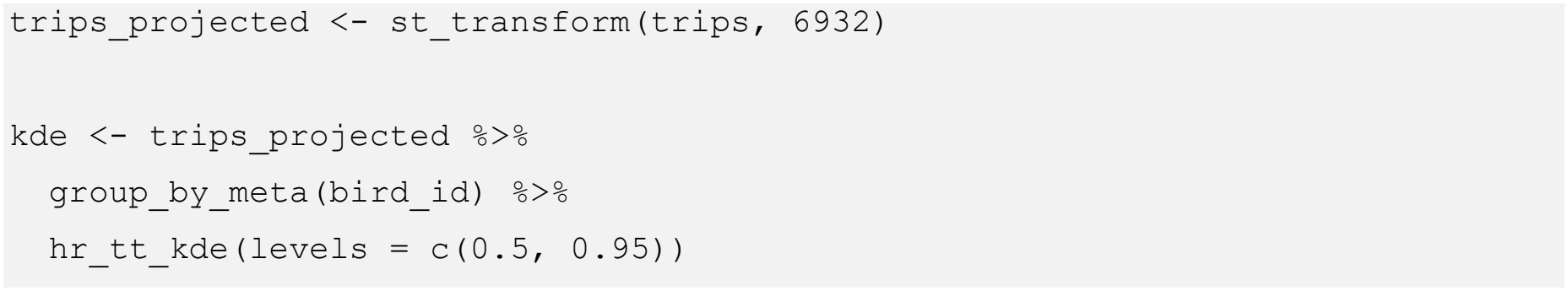

Autocorrelated KDEs based on continuous-time movement models via the **ctmm** package (Calabrese et al., 2016) can be estimated using **ctmm_tt_fit()** and **hr_tt_akde()**.

UD estimation with dynamic Brownian bridge or dynamic bivariate Gaussian bridge movement models are available via the **move2utils** package (Kranstauber et al., 2026) with **hr_tt_dbbmm()** and **hr_tt_dbgb()**.

#### 2.4.4 Visualisation and animation

**tidytracks** extends the feature-rich **ggplot2** mapping framework (Wickham, 2016) with custom geometries, allowing users to layer movement data alongside contextual spatial features such as land polygons and raster basemaps. **geom_event_point()** and **geom_event_path()** display observations and event-to-event track segments, whereas **geom_track_path()** renders entire tracks as lines. While **move2** objects can be passed directly to **ggplot2::geom_sf(), tidytracks** geometry functions streamline plotting by sanitising data, converting geometries as required, and making metadata fields available to aesthetic mapping. These geometries also stamp custom metadata onto **ggplot2** layers, allowing **animate_map()** to automatically distinguish dynamic track layers from static spatial layers to animate tracks over time using **gganimate**. Home-range polygons and UD rasters can be plotted using **geom_sf()** and **tidyterra**’s **geom_spatraster()** respectively, and all **sf** objects can be passed directly to alternative mapping packages such as **leaflet** and **tmap**. Building quick quality-control maps and final publication figures from the same objects used in analysis avoids intermediate plotting datasets and ensures reproducibility.

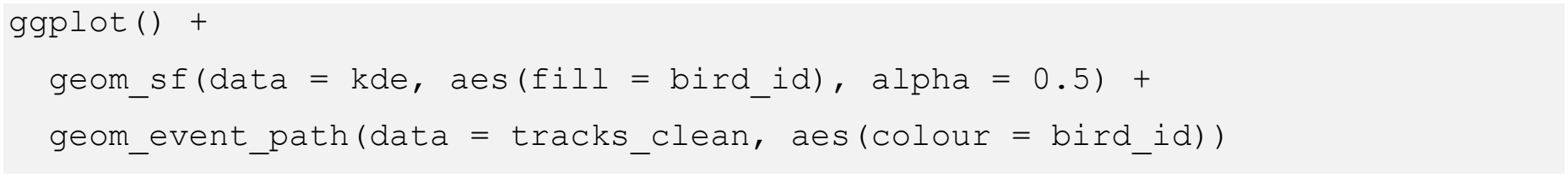

### 2.5 Performance and scalability

Data processing speed can dictate whether analyses can be run interactively: operations taking less than 10 seconds on personal computers let users explore parameters and inspect results iteratively, whereas longer execution times encourage non-interactive batch processing. Fast performance therefore supports transparency (see 2.1), and keeps **tidytracks** practical as tracking datasets grow in size and resolution. Functions operate directly on **move2**/**sf** objects, avoiding repeated class conversions. Event-level calculations are vectorised, and computationally intensive operations are implemented in C++ via **Rcpp** (Eddelbuettel et al., 2026) where benchmarking shows a worthwhile gain.

The benchmarking articles (Table 1) for common track operations and home-range estimates compare representative operations across dataset sizes and, where equivalent functions exist, against commonly used packages including **trip** (Sumner, 2011) for speed filtering, **track2KBA** (Beal et al., 2021) for trip splitting, and **amt** (Signer et al., 2019) and **adehabitatHR** (Calenge, 2006) for home-range estimation (Figure 2). In general, **tidytracks** keeps runtimes interactive as the number of events and tracks increases, with the largest gains in operations that would otherwise require repeated per-track iteration, class conversion, or R-level loops.

**Figure 2.**
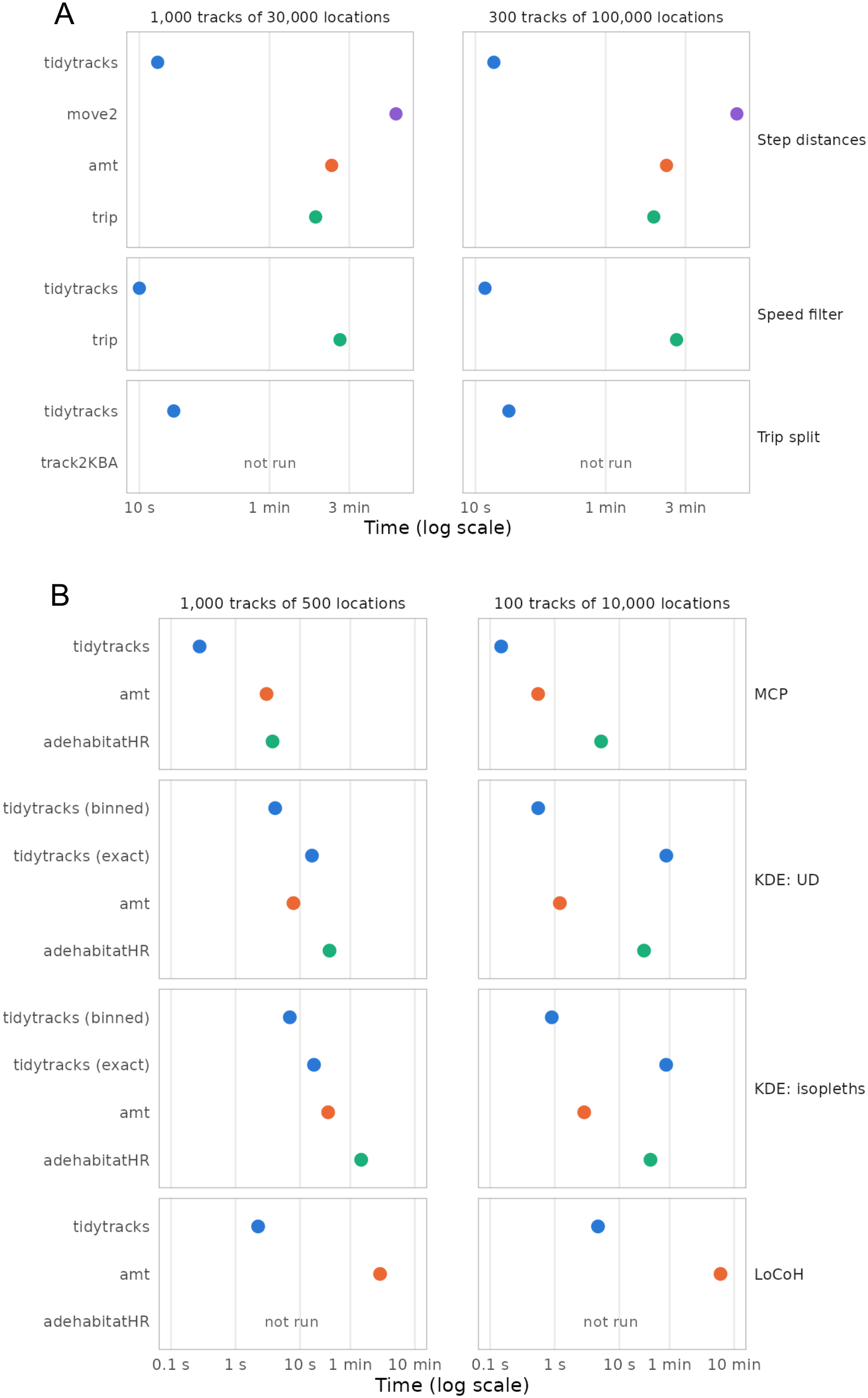
Benchmarking the speed of A. common track operations and B. home-range estimations in tidytracks against other R packages, each on two simulated datasets: many shorter tracks (left) and fewer longer tracks (right). “Not run”: estimated runtime too long. “Binned” (default) and “exact” are kernel evaluation options in hr_tt_kde(). Full details of methods, hardware and software versions are in the vignettes (Table 1).

## 3 Example application

To illustrate the core **tidytracks** workflow, we will briefly summarise the worked example in the online vignette (link in Table 1), which uses a simulated GPS tracking dataset based on Antarctic shags (*Leucocarbo bransfieldensis*), a coastal seabird. The dataset includes 9 deployments on different birds totalling 2,042 locations and was simulated for demonstration, so should not be used for biological inference. Data are read in from a CSV file using **tt_read_data()** with bird ID as the unit of tracking, and information on the sex and colony location for each bird are automatically moved to the linked metadata table. An initial plot is created using **geom_event_point()** (Figure 3A).

**Figure 3.**
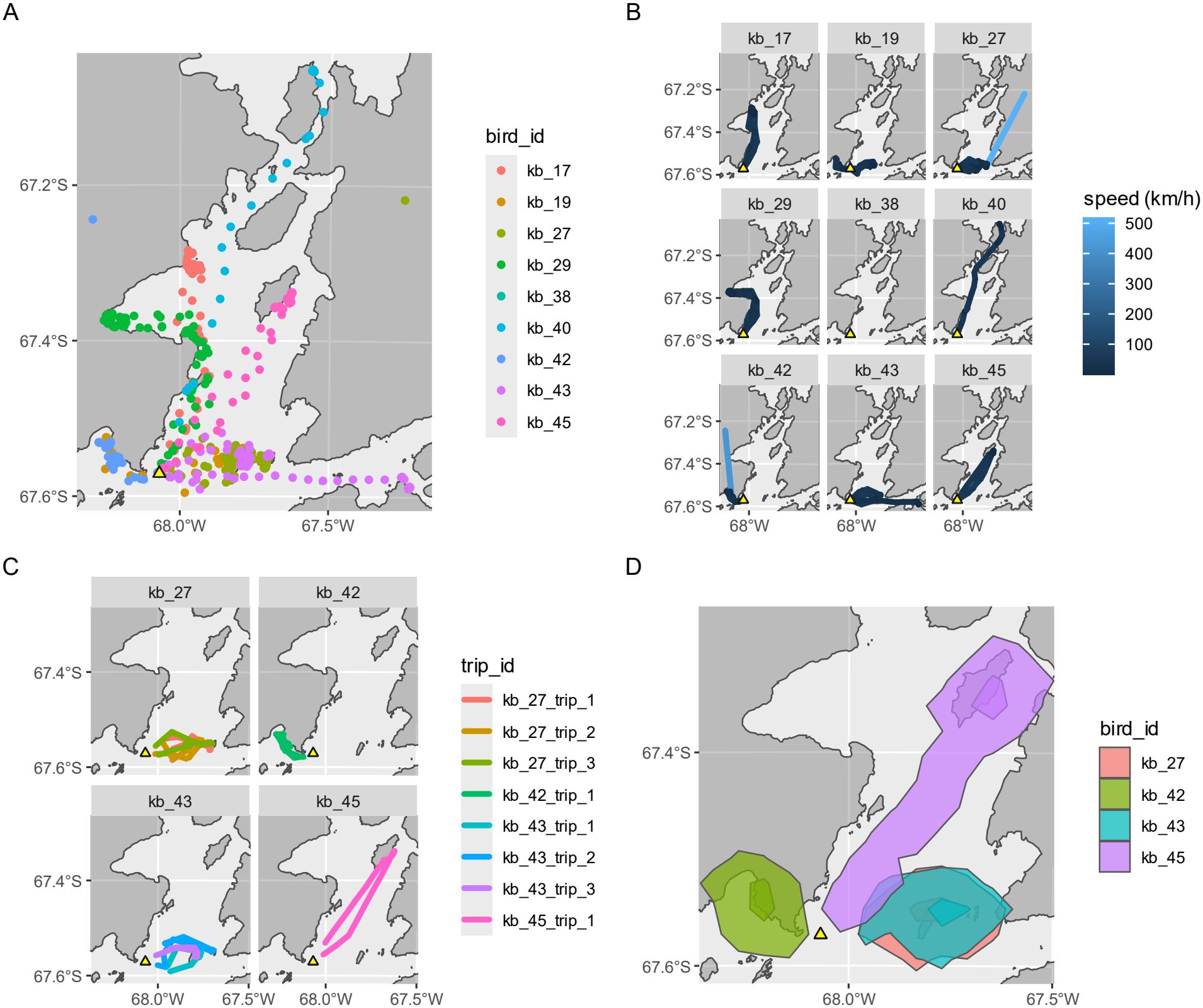
Example workflow on simulated GPS data. A. raw locations; B. step speed; C. foraging trips of females; D. 50%/95% KDE isopleths per female. Triangle: colony location.

Events are chronologically ordered within each track using **tt_order_time()**. We add speed to each event using **event_speed()**, summarise the spread of speeds in units of km/h and re-plot, colouring each track segment by speed to see where the unrealistic speeds are (Figure 3B). We apply the McConnell speed filter using **tt_clean_mcconnell()** with a maximum flight speed of 60 km/h (based on prior studies of shag flight speeds) to filter out 2 erroneous locations.

Because these birds are acting as central-place foragers, we convert the colony coordinates in the metadata into spatial point geometries using **sf_point_col()** and segment each bird’s track into discrete foraging trips using **tt_split_trips()**, using a buffer of 3 km from the colony to define a trip. This results in 1-3 complete trips per bird, with 2 birds being removed from the dataset: kb_38 did not leave the colony, and kb_40 migrated away from the colony and did not return.

We calculate trip statistics using **track_summary_stats()**, then use **filter_by_meta()** to keep only the female birds in the dataset, plotting their trips (Figure 3C). Finally, we transform the data to an appropriate CRS and estimate the core (50%) and general (95%) use areas for each bird. We use **group_by_meta(bird_id)** to group by bird rather than trip, and **hr_tt_kde()** with **levels = c(0.5, 0.95)** to return an **sf** table of the required isopleths, which are added to a ggplot using **geom_sf()** (Figure 3D).

## 4 Conclusions

R has a mature movement-ecology ecosystem. The variety of packages and object types is recognised as a challenge for newcomers to the field (Joo et al., 2020) and presents a barrier to clear code. **tidytracks** complements this ecosystem by serving as a consistent, high-performance layer for routine data preparation, quality control, exploratory summary, and visualisation, rather than replacing specialised inferential modelling tools. It combines **move2**’s modern data representation with an expressive, tidyverse-compatible grammar and fast, efficient implementations which are future-proofed for increasingly high-resolution datasets. The result is not simply shorter code: it is a workflow in which analytical units, transformations, and key decisions are easier to read, inspect, and reproduce, supporting transparent and scalable movement ecology in R.

## Author contributions

AM, EJP and PCW conceived the ideas and designed the package. AM and EJP wrote the package code. AM, EJP, PCW and HRWP wrote unit tests and documentation. EJP, PCW and AM led the writing of the manuscript. All authors contributed critically to the drafts and gave final approval for publication.

## Acknowledgements

We thank Vance Mak and Katie Delahooke for reviewing some functionality and documentation and providing feedback. EJP was supported by the Natural Environment Research Council (NERC) C-CLEAR Doctoral Training Programme (grant no. NE/S007164/1). AM is supported by UK Research and Innovation (grant no. UKRI6329). HRWP was supported by the NERC CREATES Doctoral Landscape Award (grant no. UKRI1346). This paper is a contribution to the Ecosystems CONSEC programme at British Antarctic Survey, part of the Polar Science for a Sustainable Planet science strategy funded by NERC. PCW was also funded by the NERC Antarctic Infrastructure Modernisation Programme (AIMP), Rothera Renewable Energy Project.

LLM use: During code development, GitHub Copilot with GPT-5.4-6 was used for autocomplete-style suggestions in RStudio. Claude Code using Opus 5.5 was used to speed up algorithms and facilitate translation of R code into **Rcpp**, as well as reviewing and benchmarking code against other R packages. We have clarified in the documentation of each function when the logic of an algorithm implemented by another package was reimplemented.

## Data and code availability

**tidytracks** source code is available at https://github.com/EvolEcolGroup/tidytracks and distributed under the GNU General Public License (≥3). It can be installed from R-universe at https://evolecolgroup.r-universe.dev/tidytracks. The version described here is v0.3.0.

The simulated data are distributed with the package.

## References

Beal, M., Oppel, S., Handley, J., Pearmain, E. J., MoreraPujol, V., Carneiro, A. P. B., Davies, T. E., Phillips, R. A., Taylor, P. R., Miller, M. G. R., Franco, A. M. A., Catry, I., Patrício, A. R., Regalla, A., Staniland, I., Boyd, C., Catry, P., & Dias, M. P. (2021). track2KBA: An R package for identifying important sites for biodiversity from tracking data. Methods in Ecology and Evolution, 12(12), 2372–2378. 10.1111/2041-210X.13713

Calabrese, J. M., Fleming, C. H., & Gurarie, E. (2016). ctmm: An R package for analyzing animal relocation data as a continuoustime stochastic process. Methods in Ecology and Evolution, 7(9), 1124–1132. 10.1111/2041-210X.12559

Calenge, C. (2006). The package “adehabitat” for the R software: A tool for the analysis of space and habitat use by animals. Ecological Modelling, 197(3–4), 516–519. 10.1016/j.ecolmodel.2006.03.017

Carneiro, A. P. B., Dias, M. P., Clark, B. L., Pearmain, E. J., Handley, J., Hodgson, A. R., Croxall, J. P., Phillips, R. A., Oppel, S., Morten, J. M., Lascelles, B., Cunningham, C., Taylor, F. E., Miller, M. G. R., Taylor, P. R., Bernard, A., Grémillet, D., & Davies, T. E. (2024). The BirdLife Seabird Tracking Database: 20 years of collaboration for marine conservation. Biological Conservation, 299, 110813. 10.1016/j.biocon.2024.110813

Eddelbuettel, D., Francois, R., Allaire, J., Ushey, K., Kou, Q., Russell, N., Ucar, I., Bates, D., & Chambers, J. (2026). Rcpp: Seamless R and C++ Integration. R package version 1.1.2. 10.32614/CRAN.package.Rcpp

Gitzen, R. A., Millspaugh, J. J., & Kernohan, B. J. (2006). Bandwidth Selection for Fixed-Kernel Analysis of Animal Utilization Distributions. Journal of Wildlife Management, 70(5), 1334–1344. 10.2193/0022-541X(2006)70[1334:BSFFAO]2.0.CO;2

Hijmans, R. J., Brown, A., Barbosa, A. M., Cordano, E., & Dyba, K. (2026). terra: Spatial Data Analysis. R package version 1.9-60. 10.32614/CRAN.package.terra

Joo, R., Boone, M. E., Clay, T. A., Patrick, S. C., ClusellaTrullas, S., & Basille, M. (2020). Navigating through the R packages for movement. Journal of Animal Ecology, 89(1), 248–267. 10.1111/1365-2656.13116

Kays, R., Davidson, S. C., Berger, M., Bohrer, G., Fiedler, W., Flack, A., Hirt, J., Hahn, C., Gauggel, D., Russell, B., Kölzsch, A., Lohr, A., Partecke, J., Quetting, M., Safi, K., Scharf, A., Schneider, G., Lang, I., Schaeuffelhut, F., … Wikelski, M. (2022). The Movebank system for studying global animal movement and demography. Methods in Ecology and Evolution, 13(2), 419–431. 10.1111/2041-210X.13767

Kranstauber, B., Safi, K., & Scharf, A. K. (2024). move2: R package for processing movement data. Methods in Ecology and Evolution, 15(9), 1561–1567. 10.1111/2041-210X.14383

Kranstauber, B., Safi, K., & Scharf, A. K. (2026). move2utils: A utility toolkit for the move2 ecosystem. bioRxiv, 2026.07.07.736908. 10.64898/2026.07.07.736908

McConnell, B. J., Chambers, C., & Fedak, M. A. (1992). Foraging ecology of southern elephant seals in relation to the bathymetry and productivity of the Southern Ocean. Antarctic Science, 4(4), 393–398. 10.1017/S0954102092000580

Nathan, R., Monk, C. T., Arlinghaus, R., Adam, T., Alós, J., Assaf, M., Baktoft, H., Beardsworth, C. E., Bertram, M. G., Bijleveld, A. I., Brodin, T., Brooks, J. L., Campos-Candela, A., Cooke, S. J., Gjelland, K. Ø., Gupte, P. R., Harel, R., Hellström, G., Jeltsch, F., … Jarić, I. (2022). Big-data approaches lead to an increased understanding of the ecology of animal movement. Science, 375(6582), eabg1780. 10.1126/science.abg1780

Pebesma, E. (2018). Simple Features for R: Standardized Support for Spatial Vector Data. The R Journal, 10(1), 439–446. 10.32614/RJ-2018-009

Pebesma, E., Mailund, T., & Hiebert, J. (2016). Measurement Units in R. The R Journal, 8(2), 486–494. 10.32614/RJ-2016-061

R Core Team. (2026). R: A Language and Environment for Statistical Computing. R Foundation for Statistical Computing, Vienna, Austria. https://www.R-project.org/

Signer, J., Fieberg, J., & Avgar, T. (2019). Animal movement tools (amt): R package for managing tracking data and conducting habitat selection analyses. Ecology and Evolution, 9(2), 880–890. 10.1002/ece3.4823

Sumner, M. D. (2011). The Tag Location Problem [Ph.D. thesis, University of Tasmania]. https://figshare.utas.edu.au/articles/thesis/The_tag_location_problem/23209538

Wickham, H. (2016). ggplot2: Elegant Graphics for Data Analysis. Springer-Verlag New York. 10.1007/978-3-319-24277-4

Wickham, H., Averick, M., Bryan, J., Chang, W., McGowan, L., François, R., Grolemund, G., Hayes, A., Henry, L., Hester, J., Kuhn, M., Pedersen, T., Miller, E., Bache, S., Müller, K., Ooms, J., Robinson, D., Seidel, D., Spinu, V., … Yutani, H. (2019). Welcome to the Tidyverse. Journal of Open Source Software, 4(43), 1686. 10.21105/joss.01686

